# Parallel development of multiple fluorescent protein-based biosensors using domains derived from sensor histidine kinases

**DOI:** 10.64898/2026.12.20.775681

**Authors:** Saaya Hario, Ian K. Blaby, Takuya Terai, Robert E. Campbell

**Author notes:** Corresponding author. (R.E.C.).

## Abstract

Single green fluorescent protein (GFP)-based biosensors enable the fluorescence-based detection of target molecules or ions in tissues. These biosensors consist of GFP fused to a sensor domain via linkers, such that binding of the target to the sensor domain alters the fluorescence emitted by GFP. Developing each new biosensor has traditionally been a time-consuming and labor-intensive process. Here we describe a strategy to produce multiple high quality biosensor prototypes, enabling the parallel development of biosensors for a broad range of targets. Central to this approach is the generation of multiple biosensors by systematically exploiting the inherent conformational changes induced by target binding to sensor domains derived from sensor histidine kinase proteins. We demonstrate the advantages of this strategy by the parallel development of robust biosensors for L-serine, succinate, boric acid, nitrate, and zinc ion, that have fluorescence responses of Δ*F*/*F* = 6 - 20 and that function in mammalian cells.

## INTRODUCTION

Green fluorescent protein (GFP)-based biosensors are widely-used imaging tools that can be used for fluorescence detection and visualization of target molecules and molecular ions in cells and tissues.^1^ While there are multiple design strategies for developing GFP-based biosensors, the single GFP-based intensiometric biosensor strategy tends to be preferred due to the high levels of performance that can be achieved with a suitably designed and optimized biosensor. Indeed, the high performance biosensors jGCaMP8,^2^ iGluSnFr3,^3^ eLACCO2,^4^ and Citroff1,^5^ are all examples of single GFP-based intensiometric biosensors. In the single GFP-based biosensor design, a conformationally responsive sensor domain (SD) is connected, via short linkers, to GFP at a permissive site (designated as the bulge region) that is close proximity to the GFP chromophore.^6^ Binding of the SD to its corresponding target molecule or ion induces a conformational change that propagates through the linkers and causes a change in the protonation state or environment of the GFP chromophore (**Figure 1A,B**). This change in the protonation state or environment of the chromophore leads to changes in fluorescence intensity that can be readily observed in cells or tissues using appropriate instruments.

**Figure 1.**
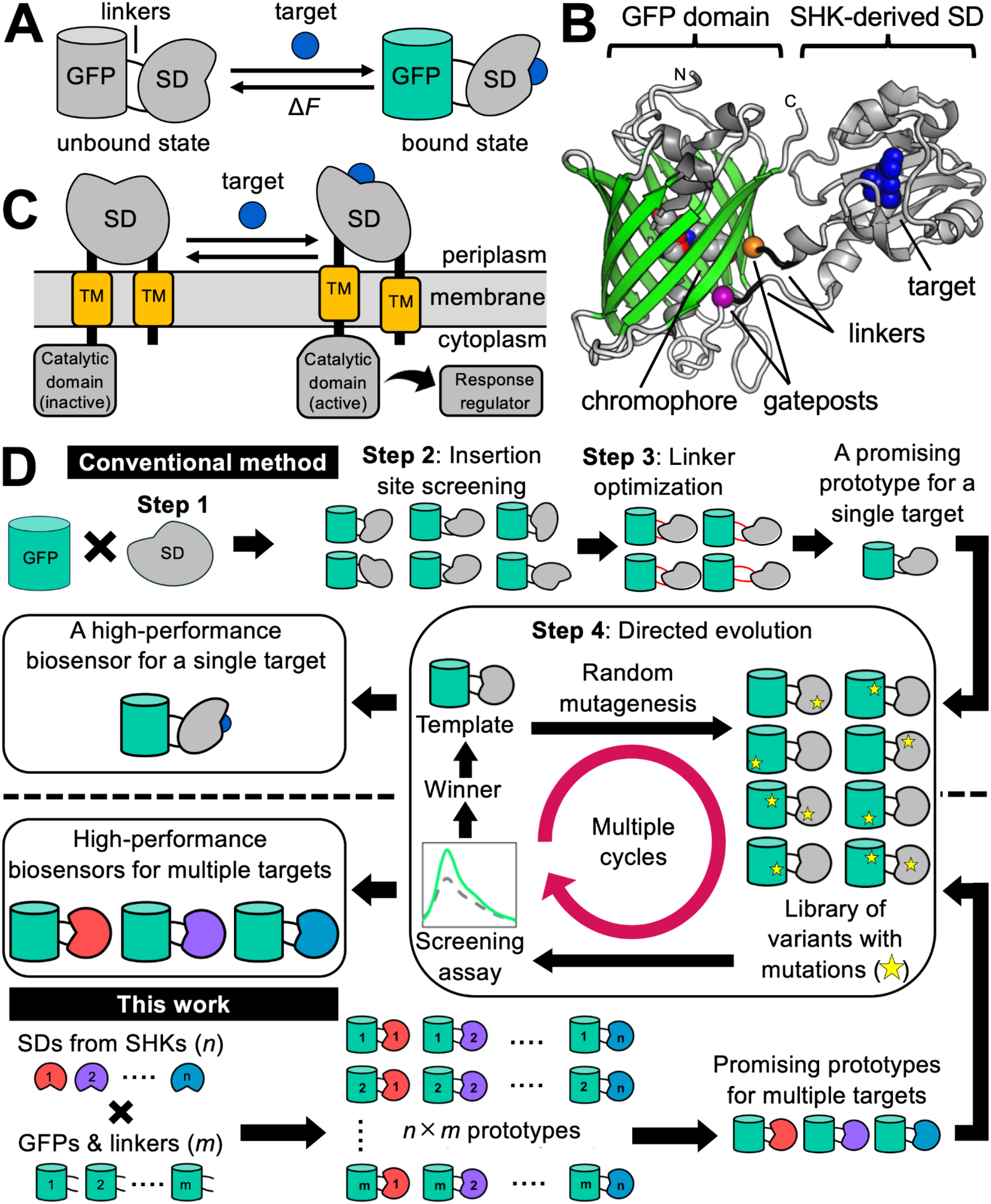
Overview of the research. (**A**) Schematic representation of a single GFP-based biosensor. In this representation, the fluorescence increases upon binding to the target (a direct response), but biosensors that decrease fluorescence (an inverse response) are also possible. (**B**) The previously reported x-ray crystal structure (PDB ID: 6LNP) of Citron1, as a representative and relevant example of a single GFP-based biosensor.^5^ The gate post residues represent the first and last residues of GFP at the point of SD insertion, and often play key roles in the fluorescence response mechanism.^6^ (**C**) Schematic representation of how ligand binding to the periplasmic SD of a SHK causes a conformational change that is propagated through the transmembrane (TM) helices attached to the N- and C-terminal ends of the SD. Citron1, and the new single GFP-based biosensors developed in this work, are designed to exploit this conformational change to modulate the fluorescence. (**D**) Schematic overview of the conventional method for development of new GFP-based biosensors, and the new approach described in this work.

While many single GFP-based biosensors have been reported, the range of different target molecules and ions remains relatively limited.^1^ Understandably, most effort has focused on biosensors expected to have the broadest impact, such as ones for ubiquitous signalling molecules,^2^ neurotransmitters,^7^ and neuromodulators.^8^ In contrast, there has been relatively limited effort on developing biosensors for primary and secondary metabolites, and less ubiquitous signalling molecules. For those biosensors that have been reported, the large majority of them suffer from shortcomings that limit their utility and widespread adoption. Common limitations include low brightness (often due to low folding and chromophore maturation efficiency), low response to the target of interest, and affinity for their target that is outside of the biologically-relevant range. Fortunately, in many cases, these caveats can be overcome by further protein engineering efforts.

As an example of a biosensor development effort, we previously developed both direct-response and inverse-response GFP-based citrate biosensors designated Citron1 and Citroff1, respectively, using the SD of the *Klebsiella pneumoniae* CitA protein^5^ (**Figure 1B**). CitA is an example of a sensor histidine kinase (SHK) protein that serves as one component of a bacterial two-component sensory transduction system (TCS).^9^ Many SHKs are composed of a periplasmic SD linked at both ends to transmembrane helices. On the cytoplasmic side of the second transmembrane helix is the catalytic domain (i.e., the histidine kinase) that is regulated by the conformational change in the SD,^10^ and in turn regulates the response regulator protein (the second component of the TCS) via phosphorylation (**Figure 1C**). SHKs employ a variety of different SDs with a range of tertiary structures,^11^ but they most likely share the common feature that, upon binding to their target, they must undergo a conformational change that propagates to the cytosolic catalytic domain.^12^ With the development of Citron1 and Citroff1, we demonstrated that conformational change in the SD of the CitA SHK could be exploited for the development of single GFP-based biosensors.

As illustrated by the example of the Citron1 and Citroff1, biosensors against new targets, and with close to ideal properties, can be developed through extensive protein engineering efforts.^5^ In the most general sense, the conventional development process is composed of four main steps: step 1) identification of a SD that undergoes a substantial conformational change upon binding to the target of interest; step 2) development of an initial prototype by inserting GFP into various positions in the SD (or inserting the SD into GFP) with the aim of discovering a construct that undergoes a significant change in fluorescence in response to target binding; step 3) improving the biosensor performance by optimization of linker length and linker sequence; and step 4) further improvement of biosensor performance by directed evolution (**Figure 1D top**).

In this work, we establish a strategy to streamline the development of new GFP-based biosensors by addressing some of the major challenges associated with steps 1, 2, and 3 (**Figure 1D top**). For step 1, the major challenge is identification of a SD that, based on the existing literature, has the required ligand specificity and undergoes a large-scale conformational change that could be mechanistically useful for modulating the environment of the GFP chromophore. While many protein-based binding domains are very well characterized in terms of ligand specificity, there is a more limited selection of proteins that are well-characterized in terms of their binding-dependent global or localized conformational changes. SHKs are one family of proteins for which the binding-dependent conformational change is generally well understood, even if the details differ from protein to protein.^12^ For step 2, the major challenge is identification of locations within the SD that tolerate linkage to GFP, and which undergoes a substantial conformational change. Such sites are typically found by the brute force approach of testing as many possible linkage sites as possible.^13,14^ One scenario where this challenge is avoided altogether is when the termini of the SD are known to undergo a conformational change, as in the SDs of SHKs (**Figure 1C**). Finally, for step 3, the major challenge is to identify the optimal length and sequence of the linkers that connect the SD to GFP. When the linkers are too short, the GFP and the SD can potentially interfere with folding of each other due to steric clashes. When the linkers are too long, the conformational change within the SD may not be efficiently propagated to the GFP chromophore environment. Researcher experience and chemical intuition, aided by accurate protein structure predications,^15^ can be the key to success at this stage. Another reasonable strategy is to start with linkers that have proven effective in previously reported high-performance biosensors.

In this work we describe an approach for the development of biosensors that addresses or circumvents the challenges described in the previous paragraph (**Figure 1D bottom**). This approach is built upon the foundation of our previous work to develop biosensors using the SD of the CitA SHK. Specifically, we describe the extension of this strategy to 32 SHK SDs (addressing the main challenges of step 1 and 2), in combination with seven different GFP (plus linker) domains from high performance biosensors (addressing the main challenge of step 3). This strategy led to the parallel development of five new biosensors that required only directed evolution (step 4) to reach high levels of performance. We expect that this strategy is likely to be applicable to many different SHK SDs, leading to a wide variety of new biosensors for novel and unprecedented targets.

## RESULTS

### Preliminary testing of GFP and linker combinations with a SHK-derived SD

For all stages of biosensor engineering, *Escherichia coli* (*E. coli*) was used because it enables convenient protein expression, extraction, and testing across a diverse range of ligands. Furthermore, biosensors developed in *E. coli* typically retain their function when expressed in mammalian cells. We initially sought to explore the feasibility of construction of prototypes based on SHK-derived SDs and various GFP and linker combinations. Accordingly, we first created a series of biosensor prototypes using the SD of the fumarate- and malate-responsive DcuS SHK.^16^ GFPs and linkers combinations (**Figure 2**) were derived from *Aequorea* GFP-based high-performance biosensors Citron1,^5^ Citroff1,^5^ iLACCO1,^17^ eLACCO2,^4^ ncpGCaMP6,^18^ and the mNeonGreen-based mNG-GECO1.^19^ Of these six biosensors, four of them (Citron1, Citroff1, ncpGCaMP6S, and mNG-GECO1) had the correct non-circularly permuted (ncp) topology for insertion of a SHK-derived SD into the permissive bulge region^6^ of the GFP. For iLACCO1 and eLACCO2, the topology of GFPs had to be changed from circularly permuted (cp) to ncp to accommodate SD insertion. In the original development of iLACCO1, the LldR (L-lactate-binding transcription factor) SD was connected directly to the gate post residue colored orange in **Figure 1B** (see also **Table S1**), with no intervening linker residues. With the expectation that at least one residue of linker might be necessary for allowing proper folding of both the GFP domain and the SD, we included one additional LldR-derived residue (Arg) as a linker in the iLACCO1-derived GFP variant designated **C** (**Figure 2**). The iLACCO1-derived GFP variant designated **D** (**Figure 2**) has no C-terminal linker (**Table S1**).

**Figure 2.**
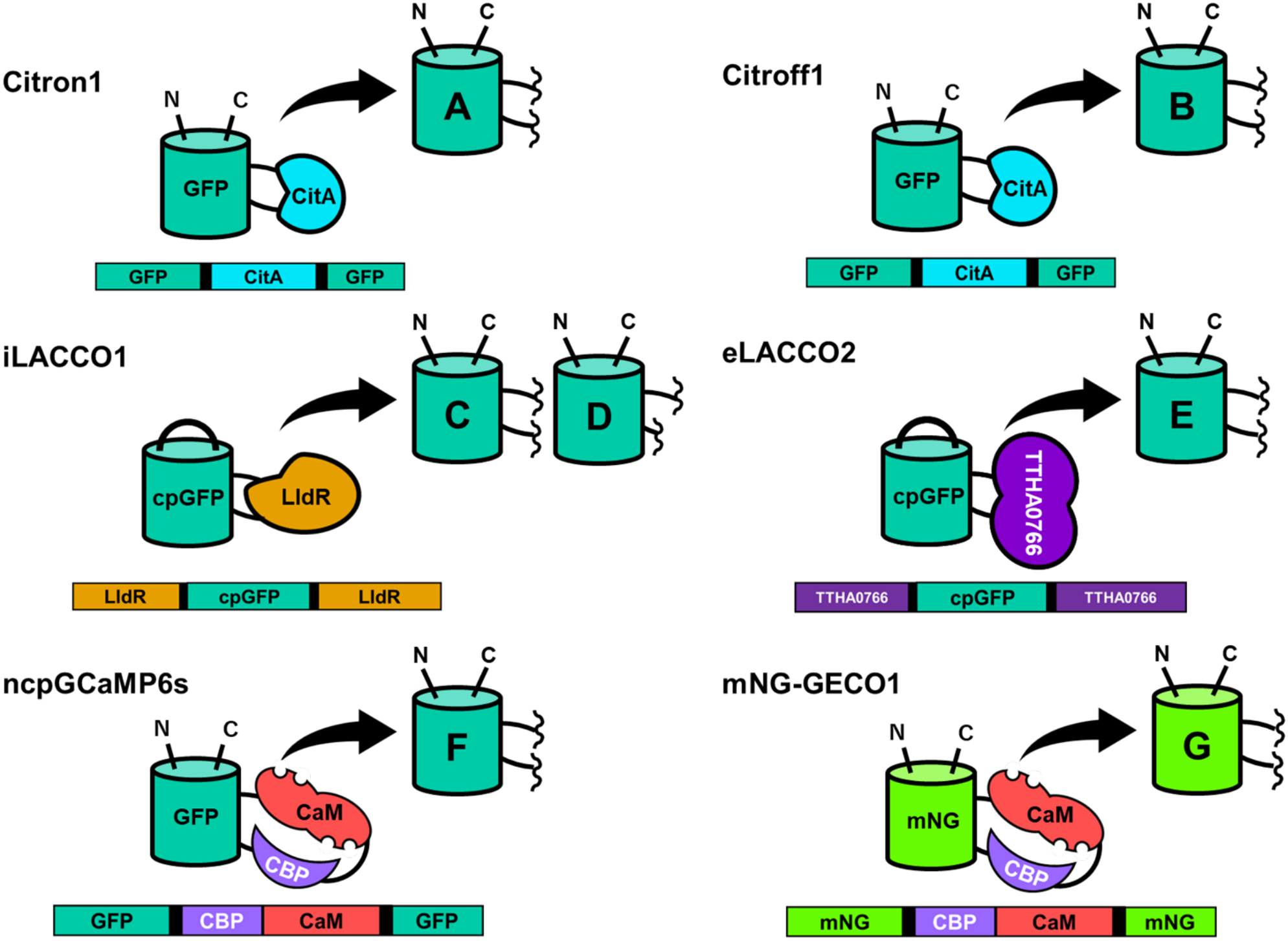
GFP-linkers candidates for library creation. Schematic representations of the biosensors that the seven GFP and linker combinations were obtained from. Combination **A** was derived from Citron1, a direct-response citrate biosensor composed of GFP and CitA, a citrate binding protein. Combination **B** was derived from Citroff1, an inverse-response citrate biosensor composed of GFP and CitA.^5^ Combination **C** and **D** were derived from iLACCO1, an intracellular L-lactate biosensor composed of cpGFP and LldR, L-lactate binding transcriptional factor.^17^ Combination **E** was derived from eLACCO2, an extracellular L-lactate biosensor composed of cpGFP and *Thermus thermophilis* TTHA0766 L-lactate binding periplasmic protein.^4^ Combination **F** was derived from ncpGCaMP6s, a calcium ion biosensor composed of GFP, calmodulin (CaM), and CaM-binding protein (CBP).^18^ Combination **G** was derived from mNG-GECO1 composed of mNeonGreen, CaM, and CBP.^19^

Fluorescence assays of the seven DcuS SD constructs revealed that: Citroff1 (**B**), iLACCO1 (both linker variants **C** and **D**), and mNG-GECO1 (**G**) variants retained substantial green fluorescence intensity; Citron1 (**A**) and eLACCO2 (**E**) variants retained low but measurable green fluorescence intensity; and ncpGCaMP6s (**F**) was extremely dim with < 1% fluorescence intensity compared to the control GFP (**Figures S1A,B**). Citron1-, Citroff1-, iLACCO1-, and eLACCO2-derived variants gave 10 -20% fluorescent responses in response to fumarate and malate, while the mNG-GECO1-derived variant gave a negligible response that was comparable to the GFP-only control. The ncpGCaMP6-derived variant gave a 20% response to L-malate and a smaller response to fumarate. Overall, we considered the results of this initial prototype screening to be encouraging since all the prototypes exhibited some fluorescence (albeit quite dim in the case of the ncpGCaMP6s variant) and some exhibited fluorescent responses that are comparable to those that are often obtained following step 2 (**Figure 1D**) of the conventional biosensor development method.^5,17^ Accordingly, we decided to move ahead and use the seven GFP and linker combinations to create a larger library of SHK SD-based biosensor prototypes.

### Creation of a library of biosensor prototypes incorporating 32 SHK-derived SDs

To create a library of biosensor prototypes, we selected SHK-derived SDs that had been previously characterized and had known ligand specificities. Notably, our goal was not to develop optimized biosensors for every selected SD, but rather to systematically explore the versatility and scope of our protocol. Based on a recently published comprehensive review,^11^ we identified 32 SHK SDs for inclusion. These proteins can be grouped into distinct structural categories, each associated with a different mode of conformational change upon ligand binding, including piston shift, scissoring, helical rotation, or combinations of them.^12^ We selected 32 proteins that belong to different ligand-binding domain (LBD) families, sCache_3_2, sCache_2, dCache_1, PhoQ_sensor, PilJ, TarH, 4HB_MCP_1, KinB_sensor, AbfS_sensor, Peripla_BP_4, 2CSK_N, CHASE3, and DAHL. PilJ, TarH, and 4HB_MCP_1 are methyl-accepting chemotaxis proteins (MCP), which do not contain an HK domain but instead regulate the activity of a separate HK enzyme.^11^ For simplicity, in this work we use SHK to collectively refer to both MCPs and SHKs. An important consideration was deciding, for each protein, exactly where the periplasmic SD began and ended (i.e., the cut-off points). For proteins lacking crystal structures, we applied a systematic set of cut-off rules based on primary sequence and AlphaFold models. For SHK SDs in the sCache_3_2 category, we performed sequence alignment with the CitA domain of Citron1 and Citroff1 to define the boundaries since CitA belongs to this category. For other proteins that belong to sCache_2, dCache_1, PhoQ_sensor, PilJ, TarH, 4HB_MCP_1, KinB_sensor, AbfS_sensor, Peripla_BP_4, 2CSK_N, CHASE3, and DAHL, domain boundaries (intracellular region, transmembrane module, and extracellular ligand-binding domain) were assigned using InterProScan^20^ and cut-off points were determined using crystal structures or AlphaFold-predicted structures of the extracellular regions. In particular, dCache_1 proteins are composed of two modules, a membrane-distal module and a membrane-proximal module, and only the membrane-distal module with binding pocket was used as a SD. Synthetic genes encoding each SHK SDs inserted into one of the seven different GFP and linker combinations were prepared. In total, 224 biosensor prototypes were constructed and screened for changes in fluorescence intensity in response to their previously reported target ligands. The detailed information of 32 SHK SDs and library creation is described in **Table S1-2**.

### Screening of the biosensor prototype library

Plasmids containing each of the synthetic genes for the 224 biosensor prototypes were used to transform *E. coli*, proteins were expressed and extracted, and fluorescence assays were performed in the absence and presence of the respective target ion or molecule. EGFP was expressed in parallel as a control in each assay. A heatmap summarizing the Δ*F*/*F* values (*F*_on-state_ -*F*_off-state_/ *F*_off-state_) for all biosensor prototypes is shown in **Figure 3**, with individual prototype names, target ligands, and corresponding Δ*F*/*F* values provided in **Table S3**. Ligand concentrations used for screening were determined by consideration of both their solubility and intracellular concentration if reported. Gray boxes represent variants with negligible fluorescence for which no Δ*F*/*F* values could be determined. Variants with GFP and linkers obtained from Citron1 (GFP variant **A** in **Figure 2**) and eLACCO2 (GFP variant **E** in **Figure 2**) tended to show larger Δ*F*/*F* in many SHK biosensors. Variants with GFP and linkers obtained from eLACCO2 (GFP variant **E** in **Figure 2**) and mNG-GECO1 (GFP variant **G** in **Figure 2**) were bright in many SHK biosensors, however, Δ*F*/*F* values were small for mNG-GECO1 (GFP variant **G** in **Figure 2**) variants. ncpGCaMP6 (GFP variant **F** in **Figure 2**) and iLACCO1 (GFP variants **C** and **D** in **Figure 2**) variants were usually dim and non-fluorescent in many of the constructs. Of the two GFP variants derived from iLACCO1, variant **C** with the extra linker residue relative to variant **D**, resulted in a modest increase (15/32 for **C** versus 12/32 for **D**) in the number of fluorescent constructs.

**Figure 3.**
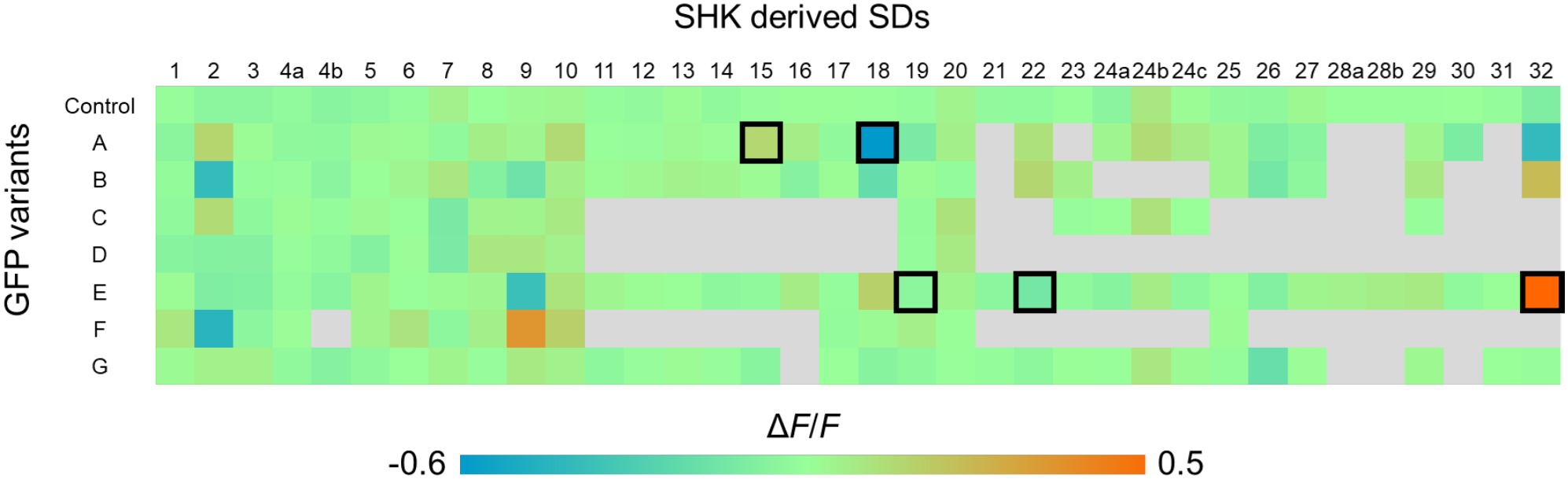
Heatmap of the fluorescent responses obtained from screening the library of 224 biosensor prototypes created by making all combinations of 32 SDs and 7 distinct biosensor-derived GFP and linker variants. Each column represents distinct SDs and assay conditions, as detailed in **Table S3**. Columns labeled with a lower case letter represent the same SD tested with different target ligands. Each row represents one of the GFP domains represented in Figure 2. These include the GFP as a control and linkers derived from Citron1 (**A**), Citroff1 (**B**), iLACCO1 (longer linker) (**C**), iLACCO1 (no linker) (**D**), eLACCO2 (**E**), ncpGCaMP6 (**F**), and mNG-GECO1 (**G**). Each box represents the assay results of a specific biosensor prototype tested with a specific ligand. The first row represents the assay results of a GFP control for each assay condition. Selected variants for further engineering are highlighted in bold boxes. Average of *n* = 3 is shown.

Although the library of prototypes had yielded only biosensors with relatively small target-dependent changes in fluorescence, we speculated that these prototypes had potential to yield high-performance biosensors using only directed evolution. Our rationale was that these prototype designs incorporated all of the key elements necessary for creating a high performance biosensor, and it was only the idiosyncrasies of each specific SD domain that had to be overcome to achieve this goal. To test this hypothesis, we selected several prototypes for further engineering based on fluorescence intensity relative to the EGFP control and perceived ease of functional screening. Five candidates were chosen: the L-serine-binding Tsr SD (in TarH category)^21^ fused with GFP variant **A** (Δ*F*/*F* = 0.11); the succinate-binding DctB_B SD (in dCache_1 category)^22^ fused with GFP variant **E** (Δ*F*/*F* = -0.15); the nitrate-binding McpN SD (in PilJ category)^23^ fused with GFP variant **A** (Δ*F*/*F* = -0.56); the boric acid-binding McpB SD (in the 4HB_MCP_1 category)^24^ fused with GFP variant **E** (Δ*F*/*F* = -0.072); and the zinc ion (Zn^2+^)-binding SD CzcS (not annotated but similar to sCache_3_2)^25^ fused with GFP variant **E** (Δ*F*/*F* = 0.50). Notably, these prototypes range from being essentially non-responsive (i.e., Tsr and McpB) to having some of the largest fluorescence responses in the library (i.e., McpN and CzcS). Furthermore, we selected these five candidates from different categories to explore a variety of prototype designs and determine if some represented more or less promising prototypes for biosensor development.

### Development and *in vitro* characterization of L-serine, succinate, nitrate, boric acid, and Zn^2+^ biosensors

For each biosensor prototype selected for further development, directed evolution (with libraries created by error-prone PCR of the whole gene), was performed without the usual preceding steps of linker length optimization and linker sequence optimization. However, because we used whole-gene error-prone PCR to create libraries for directed evolution, the linker regions were still subject to sequence optimization (but not length optimization). Directed evolution was carried out based on the parameter of Δ*F*/*F* for 5 rounds for the L-serine biosensor, 8 rounds for the succinate biosensor, 8 rounds for the nitrate biosensor, 7 rounds for the boric acid biosensor, and 3 rounds for the Zn^2+^ biosensor. No specific Δ*F*/*F* threshold was predetermined as the endpoint for directed evolution. Although explicit linker optimization was skipped, mutations arose in the linkers (or immediately adjacent to the linkers) for many biosensors during directed evolution. The *in vitro* characterization data is summarized in **Table 1**. Here, Δ*F*/*F* values are defined as *F*_max_ -*F*_min_/ *F*_min_.

**Table 1.**
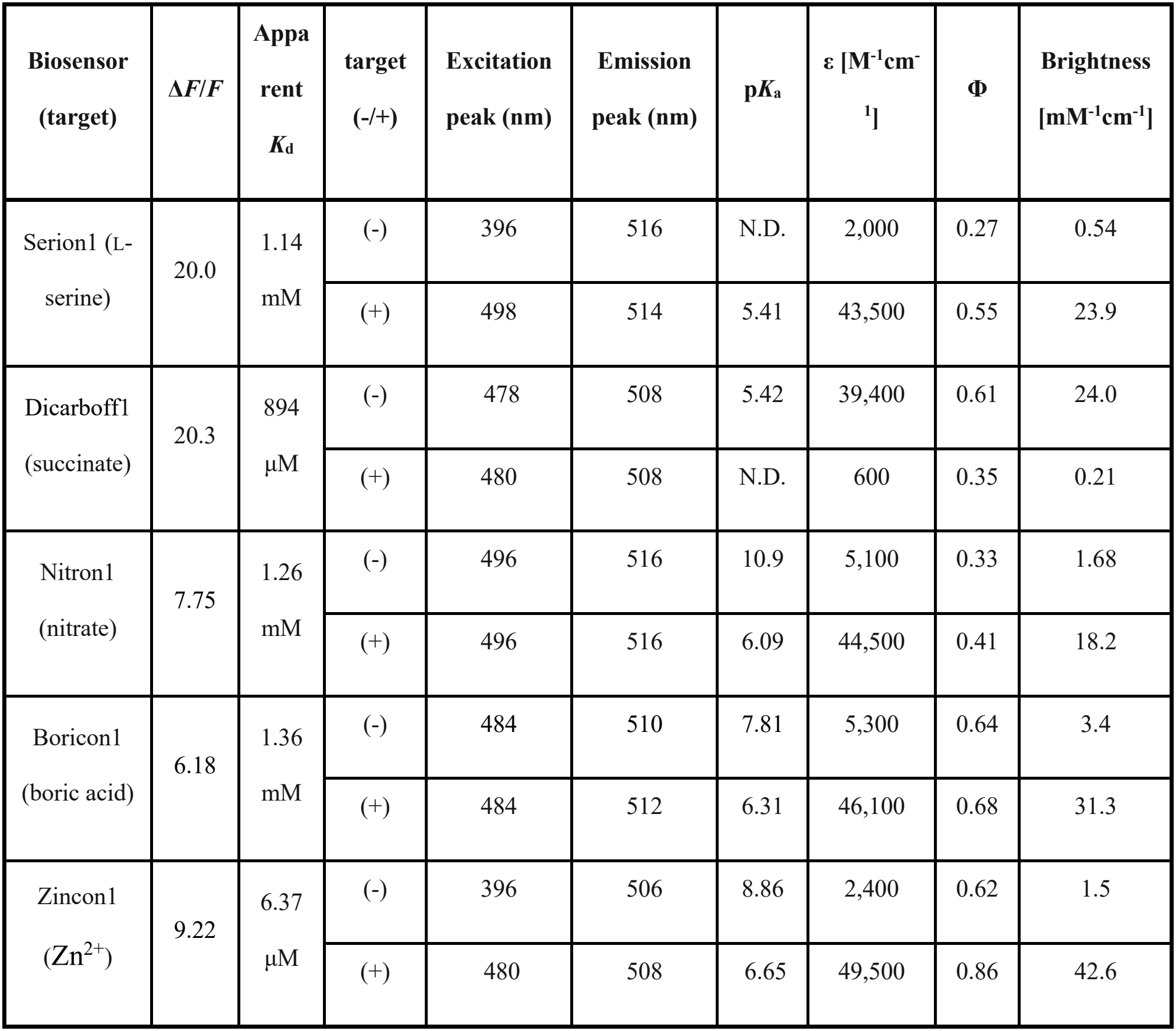
Photophysical and biochemical properties of five new biosensors.

| **Biosensor (target)** | **Δ*F*/*F*** | **Apparent *K*<sub>d</sub>** | **target (-/+)** | **Excitation peak (nm)** | **Emission peak (nm)** | **p*K*<sub>a</sub>** | **ε [M<sup>-1</sup>cm<sup>-1</sup>]** | **Φ** | **Brightness [mM<sup>-1</sup>cm<sup>-1</sup>]** |
|---|---|---|---|---|---|---|---|---|---|
| Serion1 (L-serine) | 20.0 | 1.14 mM | (-) | 396 | 516 | N.D. | 2,000 | 0.27 | 0.54 |
|  |  |  | (+) | 498 | 514 | 5.41 | 43,500 | 0.55 | 23.9 |
| Dicarboff1 (succinate) | 20.3 | 894 μM | (-) | 478 | 508 | 5.42 | 39,400 | 0.61 | 24.0 |
|  |  |  | (+) | 480 | 508 | N.D. | 600 | 0.35 | 0.21 |
| Nitron1 (nitrate) | 7.75 | 1.26 mM | (-) | 496 | 516 | 10.9 | 5,100 | 0.33 | 1.68 |
|  |  |  | (+) | 496 | 516 | 6.09 | 44,500 | 0.41 | 18.2 |
| Boricon1 (boric acid) | 6.18 | 1.36 mM | (-) | 484 | 510 | 7.81 | 5,300 | 0.64 | 3.4 |
|  |  |  | (+) | 484 | 512 | 6.31 | 46,100 | 0.68 | 31.3 |
| Zincon1 (Zn<sup>2+</sup>) | 9.22 | 6.37 μM | (-) | 396 | 506 | 8.86 | 2,400 | 0.62 | 1.5 |
|  |  |  | (+) | 480 | 508 | 6.65 | 49,500 | 0.86 | 42.6 |

In the case of the L-serine biosensor, 9 mutations were introduced during 5 rounds of directed evolution, including one mutation in the C-terminal linker (**Figures 4A-B**). Performance improved rapidly during the rounds of evolution and the final variant, designated Serion1, was obtained within about one month of prototype creation. The purified final variant exhibited Δ*F*/*F* = 20 and an apparent dissociation constant, *K*_d_ of 1.1 mM (**Figures 4C-D**, **Table 1**). This biosensor is composed of the SD of *E. coli* Tsr protein in TarH family,^21^ fused with the GFP and linkers derived from Citron1. The reported *K*_d_ of wild-type Tsr is 35.6 μM,^21^ indicating that the engineered biosensor had a substantially higher *K*_d_ despite no mutations being introduced in the ligand-binding pocket. This is consistent with a previous report^21^ that ligand binding can be influenced by residues beyond the pocket itself. The p*K*_a_ values were determined as the midpoints of the fluorescence versus pH titration curves, for both the ligand-unbound and ligand-bound states, to evaluate the pH-dependence. The biosensor’s performance was consistent across the physiological pH range due to the relatively low p*K*_a_ of 5.4 for the ligand-bound state (**Table 1, Figure S2B**). One limitation of this biosensor is that the selectivity for L-serine is relatively poor, with the biosensor also exhibiting substantial responses to cysteine, asparagine, and glycine (**Figure S2C**).

**Figure 4.**
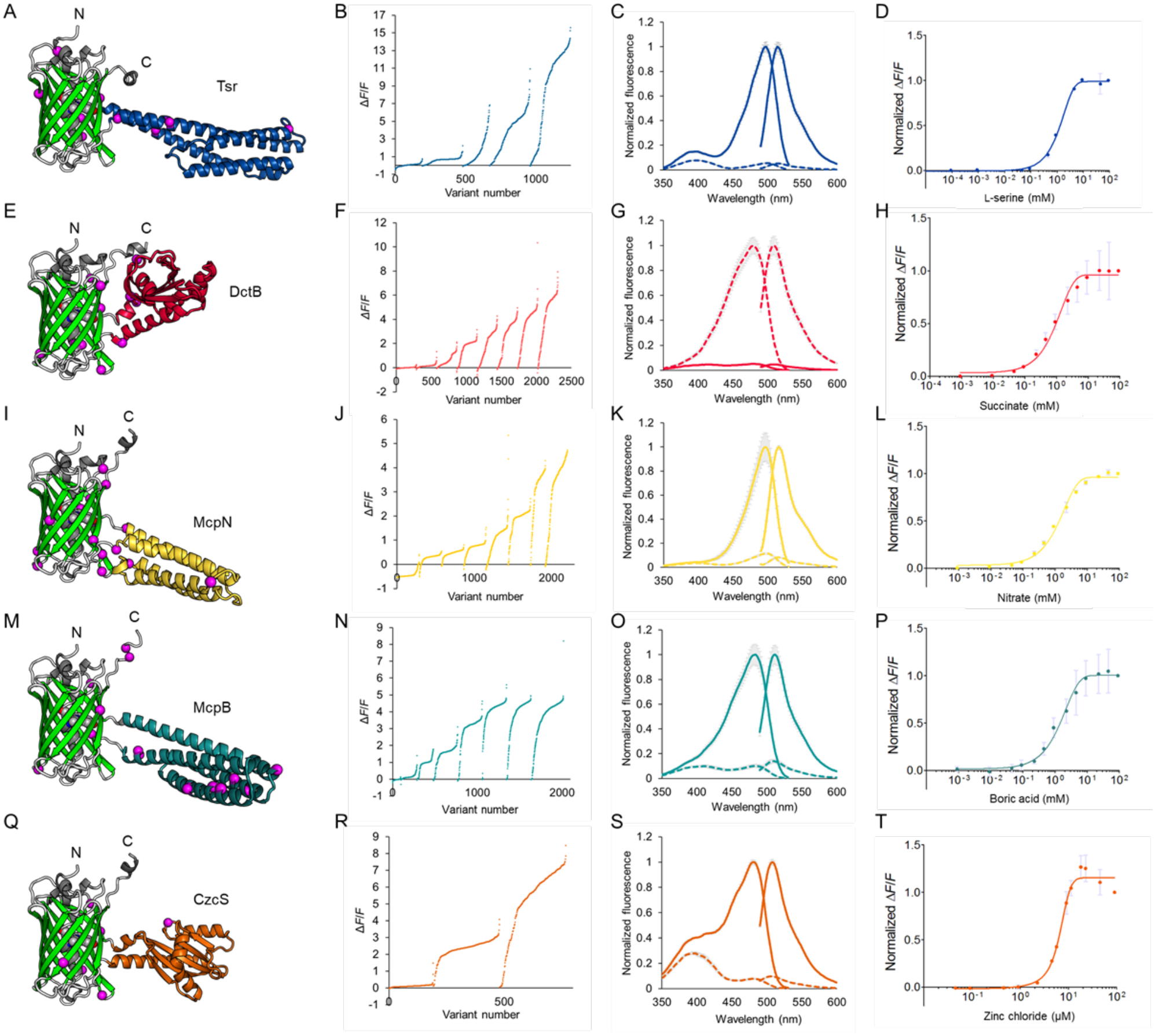
Development and *in vitro* characterization of five new biosensors. (**A-D**) Results for Serion1. The AlphaFold model of Serion1 with mutations introduced during the directed evolution shown in magenta (**A**), rank plot of Serion1 through directed evolution (**B**), excitation and emission spectra of Serion1 in the absence (dashed lines) and presence (solid lines) of L-serine (**C**), L-serine titration of Serion1 (**D**). In **C**, fluorescence intensities were normalized by dividing by the maximum intensity value separately for excitation and emission. In **D**, Δ*F*/*F* values were normalized by dividing by the maximum value. (**E**-**H**) Results for Dicarboff1 represented as in (**A**-**D**). (**I**-**L**) Results for Nitron1 represented as in (**A**-**D**). (**M**-**P**) Results for Boricon1 represented as in (**A**-**D**). (**Q**-**T**) Results for Zincon1 represented as in (**A**-**D**). *n* = 3 technical replicates, mean ± s.d. for excitation and emission spectra and titrations.

For the succinate biosensor, 12 mutations were introduced during 8 rounds of directed evolution, including one mutation in the N-terminal linker (**Figures 4E-F**). Although performance improvements occurred more gradually than with the L-serine biosensor, the final variant, designated Dicarboff1, was obtained after about two months of evolution. Dicarboff1 exhibited an inverse fluorescence response with a purified Δ*F*/*F* of 20 and an apparent *K*_d_ of 890 μM (**Figures 4G-H**, **Table 1**). This biosensor is composed of the succinate/malonate-binding domain from the *Sinorhizobium meliloti* DctB protein, a member of the d_Cache1 family,^22^ fused to GFP and linkers derived from eLACCO2. Although the membrane-proximal PAS domain was removed during engineering, Dicarboff1 retained the ligand preference of the wild-type DctB SD. However, the substantial decrease of the affinity compared to the original *K*_d_ of 13 μM^26^ could be partially due to this modification. The p*K*_a_ of the ligand-free state was 5.4, allowing consistent performance across the physiological pH range (**Figure S2E**, **Table 1**). Like the L-serine biosensor, this sensor lacked high selectivity and also responded to structurally related dicarboxylic acid-containing metabolites including L-malate, malonate, and α-ketoglutarate (**Figure S2F**).

The nitrate biosensor is composed of the SD from the *Pseudomonas aeruginosa* PAO1 McpN protein, a member of the PilJ family,^23^ fused to GFP and linkers derived from Citron1, and 16 mutations were introduced over the course of 8 rounds of directed evolution (**Figure 4I-J**). Although no mutations arose within the linker regions, one mutation was introduced immediately adjacent to the N-terminal linker in the McpN domain. The final variant, designated Nitron1, exhibited a turn-on fluorescence response with a purified Δ*F*/*F* of 7.8, and an apparent *K*_d_ of 1.3 mM (**Figures 4K-L**, **Table 1**). This apparent *K*_d_ value is substantially higher than the original McpN, *K*_d_ = 47 μM. Purified Nitron1 exhibited a p*K*_a_ of 6.1 for the ligand-bound state (**Figure S2H, Table 1**). Relative to previously reported nitrate biosensors,^27–29^ Nitron1 exhibited a larger fluorescence response and improved specificity (**Figure S2I**).

The boric acid biosensor is composed of the SD from the *Ralstonia pseudosolanacearum* Ps29 McpB protein, a member of the 4HB_MCP_1 family,^24^ fused to GFP and linkers derived from eLACCO2 (**Figure 4M**). A total of 14 mutations were introduced during 8 rounds of directed evolution (**Figures 4M-N**). The final variant, designated Boricon1, exhibited a Δ*F*/*F* of 6.2 and an apparent *K*_d_ of 1.4 mM (**Figures 4O-P**, **Table 1**) for the purified protein. One potential limitation of Boricon1 is the pH sensitivity because the p*K*_a_ of Boricon1 in ligand-bound state is 6.3 (**Figure S2K, Table 1**). Boricon1 showed specificity towards boric acid while the original McpB responds to arsenate and phosphate ^24^(**Figure S2L**).^24^

The Zn^2+^ biosensor is composed of the SD from the *Pseudomonas aeruginosa* PAO1 CzcS protein, which is most likely a member of the sCache_3_2 family, although the family annotation is currently absent.^25^ In this biosensor, CzcS is fused to the GFP from eLACCO2 and 7 mutations were introduced during only 3 rounds of directed evolution, with no mutations arising in the linker regions (**Figures 4Q-R**). The final variant, designated Zincon1, exhibited Δ*F*/*F* of 9.2 and an apparent *K*_d_ of 6.4 μM (**Figures 4S-T**, **Table 1**). This apparent *K*_d_ is similar to that of CzcS (1.7 μM). It is possible the use of a relatively low Zn^2+^ concentration (9 μM) during screening helped to bias the directed evolution towards higher affinity variants. Zincon1 showed a p*K*_a_ of 6.7 for the ligand-bound state (**Figure S2N**). Although it has been reported that magnesium ion does not cause dimerization of CzcS,^25^ Zincon1 exhibited a substantial fluorescence response to magnesium ion (**Figure S2O**).

### Mammalian cell characterization of SHK SD-based biosensors

To confirm the utility of the developed biosensors, each variant was expressed in HeLa cells and tested for fluorescence intensity changes in response to the addition of the corresponding exogenous ligand (**Figure 5**). All SHK SD-based biosensors expressed well in the cytosol of HeLa cells. Here, we define *F*_0_ as the average fluorescence intensity before the addition of reagent, and Δ*F*/*F*_0_ values = *F* -*F*_0_/ *F*_0_.

**Figure 5.**
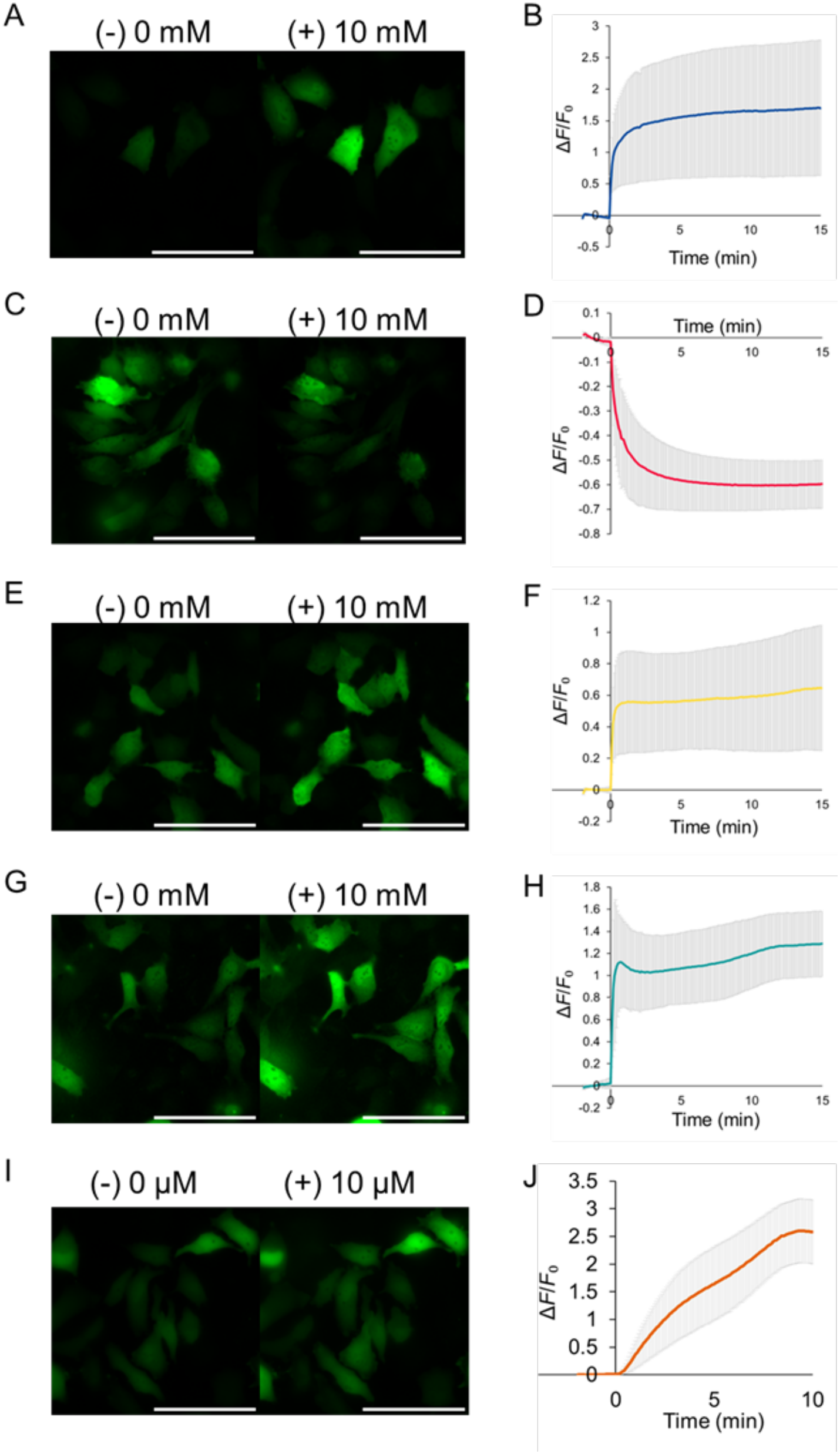
Mammalian cell characterization of SHK SD-based biosensors. (**A**) Snapshots of before and after the addition of exogenous 10 mM L-serine to the digitonin-treated HeLa cells expressing Serion1. (**B**) Time course of Δ*F*/*F*₀ of Serion1 upon the addition of 10 mM L-serine at *t* = 0. *n* = 23 cells, mean ± s.d. (**C**) Snapshots of before and after the addition of exogenous 10 mM succinate to the digitonin-treated HeLa cells expressing Dicarboff1. (**D**) Time course of Δ*F*/*F*₀ of Dicarboff1 upon the addition of 10 mM succinate at *t* = 0. *n* = 16 cells, mean ± s.d. (**E**) Snapshots of before and after the addition of exogenous 10 mM nitrate to the digitonin treated HeLa cells expressing Nitron1. (**F**) Time course of Δ*F*/*F*₀ of Nitron1 upon the addition of 10 mM nitrate at t = 0. *n* = 25 cells, mean ± s.d. (**G**) Snapshots of before and after the addition of exogenous 10 mM boric acid to the digitonin treated HeLa cells expressing Boricon1. (**H**) Time course of Δ*F*/*F*₀ of Boricon1 upon the addition of 10 mM boric acid at *t* = 0. *n* = 31 cells, mean ± s.d. (**I**) Snapshots of before and after the addition of exogenous 10 μM ZnCl_2_ to the digitonin-treated HeLa cells expressing Zincon1. (**J**) Time course of Δ*F*/*F*₀ of Zincon1 upon the addition of 10 μM ZnCl_2_ at *t* = 0. *n* = 19 cells, mean ± s.d. Scale bars represent 100 μm in all snapshots.

Intracellular L-serine plays an important role in metabolic homeostasis and is produced through several distinct biosynthetic pathways.^30^ In HeLa cells cultured in DMEM supplemented with 0.4 mM L-serine, the reported intracellular concentration is less than 100 μM.^31^ L-Serine uptake is mediated by three membrane transporter systems.^30^ When Serion1-expressing HeLa cells were permeabilized with digitonin, addition of exogenous L-serine induced a Δ*F*/*F*₀ = 1.7 ± 1.1 (**Figure 5A-B**).

Succinate is produced in the mitochondrial TCA cycle and is involved in both central metabolism and inflammation.^32^ The previously reported intracellular concentration of succinate is 1–3 μM,^33^ Upon the addition of 10 mM succinate to digitonin-treated HeLa cells, Dicarboff1 exhibited a decrease in fluorescence with Δ*F*/*F*₀ = -0.60 ± 0.10.

Nitron1 showed an increased fluorescence of Δ*F*/*F*₀ = 0.65 ± 0.40 upon the addition of 10 mM nitrate to digitonin-treated HeLa cells. The specific value of intracellular concentration of nitrate in HeLa cells has not been reported, while many nitrate transporters and their uptakes are studied.^34,35^

Boricon1 exhibited a Δ*F*/*F*₀ = 1.3 ± 0.30 following the addition of 10 mM boric acid to digitonin-treated HeLa cells. Although the intracellular concentration of boric acid has not been previously reported, to the best of our knowledge, one report has shown that a 24-hour incubation with high micromolar concentrations of boric acid can induce autophagy in HeLa cells.^36^

Zincon1 showed a robust fluorescence increase with Δ*F*/*F*₀ = 1.7 ± 1.1 upon the addition of 10 μM ZnCl_2_ to digitonin-treated HeLa cells. The signal increase persisted for over 10 minutes, consistent with observations from previously reported Zn^2+^ biosensors.^37^ Subsequent addition of 200 μM TPEN (*N*,*N*,*N*′,*N*′-tetrakis(2-pyridylmethyl)ethane-1,2-diamine), a cell-permeable Zn^2+^ chelator, caused a rapid decrease in fluorescence (**Figure S3**). Total intracellular Zn^2+^ concentrations in human cells are estimated to be 200–300 μM, whereas the free Zn^2+^ concentration is in the picomolar range.^38^ Given its high apparent *K*_d_, Zincon1 may be particularly suitable for monitoring extracellular Zn^2+^ dynamics, as has been reported with similar biosensors.^39^

## DISCUSSION

Extrapolating from our earlier success with the development of citrate biosensors that used SHK CitA-derived SD,^5^ we reasoned that other SHK-derived SDs might also serve as viable components for the construction of single GFP-based biosensors. To test this hypothesis, we generated a library of 224 prototype biosensors by combining 32 previously characterized SHK SDs with seven GFP and linker combinations derived from existing high-performance biosensors. Each construct was tested for a fluorescence response to the ligand previously reported for its corresponding SHK SD.

Although most of the variants exhibited minimal or no target-dependent fluorescence response, and only one variant approached a 50% change in Δ*F*/*F*, these results are consistent with our past experiences in biosensor development. Indeed, the low response rate among variants highlights one of the most persistent and well-known challenges in biosensor engineering: the difficulty of identifying a responsive fusion from a *de novo* design. Nevertheless, we believed that even weakly responsive prototypes could serve as a solid foundation for further optimization through directed evolution.

We based this optimism on three factors. First, the design strategy was mechanistically sound, since SHK SDs are known to undergo substantial conformational changes at their N- and C-termini upon ligand binding, and the termini served as the connection points to the GFP domain. Second, the SDs were inserted into the permissive ‘bulge’ region of GFP, a location that is well-established as being highly effective for the design of high-performance biosensors.^6^ Third, the linker sequences were transplanted directly from successful existing biosensors, ensuring that the fusion architecture was already compatible with efficient signal transduction in other contexts.

To test the viability of these prototypes, we selected five variants and subjected them to directed evolution using error-prone PCR of the full-length gene. Notably, we did not perform any explicit optimization of linker length or sequence. Despite this, all five prototypes, targeting L-serine, succinate, nitrate, boric acid, and Zn^2+^, underwent improvements in performance leading to robust fluorescence responses, within a modest number of rounds of selection. Notably, all five biosensor prototypes proved amenable to further improvement and optimization by directed evolution. There were no optimization efforts that failed to produce a substantially improved biosensor. We expect that many, if not all, of the remaining 28 prototypes produced in this work may represent viable starting points for biosensor engineering. Based on the general trends we observed in this work, the Citron1- and eLACCO2-derived GFP domains (**A** and **E**, respectively) are most suitable for developing SHK-derived SD domain-based biosensors. In contrast, ncpGCaMP6- and iLACCO-derived GFP variants (**F** and **C**,**D**, respectively) were the least suitable. A future extension of this work could involve larger-scale screening efforts to more comprehensively investigate the unexplored SDs and identify additional biosensor candidates.

Ultimately, the primary rationale for developing GFP-based biosensors is to use them to investigate cell biology *in vitro* or *in vivo*. Although a full exploration of the utility of the new biosensors for cell imaging applications is beyond the scope of this work, the cellular performance of each biosensor was validated in mammalian cells. Fluorescence imaging in digitonin-permeabilized HeLa cells confirmed the responsiveness of Serion1, Dicarboff1, Nitron1, Boricon1, and Zincon1 to their target ligands. These experiments also emphasized the utility of these sensors in future applications where monitoring metabolite dynamics or ion fluctuations in live cells is desirable. For example, Serion1 may offer new tools for studying L-serine homeostasis, which is regulated by multiple transporters including ASCT1 and ASCT2.^40,41^ Likewise, Dicarboff1 could be used to investigate succinate flux between the mitochondria and cytosol via the SLC25A10 carrier.^42^

There are a few caveats regarding the possible use of these new biosensors for biological imaging applications. For example, these biosensors generally exhibited lower affinities for their target ligands than the original SD and in some cases the affinity is probably outside of the biologically appropriate range. A decrease in apparent affinity is often observed in FP-based biosensor development because directed evolution assays are usually performed with saturating ligand concentrations, and there is little or no selective pressure to preserve high target-binding affinity. In the case of Dicarboff1, the removal of a membrane-proximal module might have also contributed to the observed decrease in affinity. For some biosensors, especially Serion1, Dicarboff1, and Zincon1, further optimization of affinity and specificity might be necessary before they are suitable for use in for practical applications. Another possible caveat regarding biosensors based on SHK-derived SDs is that these domains frequently exist as dimers,^24,25^ and this property likely extends to biosensors that incorporate these domains. Dimerization can cause complications when the biosensor is targeted via fusion to another protein that is itself multimeric. Dimerization is unlikely to cause complications when the biosensor is expressed alone as a freely-diffusing soluble protein.

In summary, our results demonstrate that SHK SDs represent robust and versatile components for the development of GFP-based biosensors. By fusing these domains to GFP and linkers from existing high-performance biosensors, we were able to generate functional prototypes that could be improved to high performance using only directed evolution, without the need for labor-intensive linker optimization. For researchers aiming to develop a biosensor for a target molecule with a corresponding SHK, we recommend adopting the design strategy outlined in this work. More broadly, our results suggest that if a conformational change at the GFP-SD interface is ensured, biosensor development can be streamlined by relying primarily on whole-gene directed evolution. Looking ahead, this approach could be scaled up to produce even larger libraries of SHK-GFP fusions, providing a powerful platform for the discovery of biosensors targeting a broader range of targets.

## Material and Methods

### General methods and materials

pBAD expression vectors were used for all the *in vitro* assays. Phusion high fidelity DNA polymerase (Thermo Fisher Scientific) was used for routine polymerase chain reaction (PCR) amplification, and Taq DNA polymerase (New England Biolabs) was used for error-prone PCR. Restriction endonucleases and rapid DNA ligation kits (Thermo Fisher Scientific) were used for plasmid construction. Products of PCR and restriction digests were purified using agarose gel electrophoresis and the GeneJET gel extraction kit (Thermo Fisher Scientific). DNA sequences were analyzed by DNA sequence service of Fasmac Co. Ltd. Fluorescence spectra and intensity were recorded on Spark plate reader (Tecan).

### Preliminary testing of GFP and linker combination with DcuS

Prototypes were created by Gibson assembly with PCR-amplified GFP and linkers of Citron1, Citroff1, iLACCO1, eLACCO2, ncpGCaMP6, and mNG-GECO1 in pBAD expression vectors and DcuS encoding plasmid ordered in gBlock. Engineered plasmids were expressed in *E. coli* strain DH10B (Thermo Fisher Scientific) in LB media supplemented with 100 µg mL^-1^ ampicillin and 0.02% L-arabinose. Proteins were extracted by B-PER bacterial protein extraction reagent (Thermo Fisher Scientific) and assayed in (-) buffer (30 mM MOPS, 100 mM KCl, pH = 7.2), (+) fumarate buffer (30 mM MOPS, 100 mM KCl, 90 mM disodium fumarate, pH = 7.2), and (+) L-malate buffer (30 mM MOPS, 100 mM KCl, 90 mM sodium L-malate, pH = 7.2). EGFP was also expressed and assayed for all the buffer conditions as a control.

### Creation of the library

Intermediates of each of the seven target vectors were generated by linearization by PCR amplification at the location intended for insertion of the DNA encoding the SHK-derived SDs, and a fragment containing unique *PaqCI* sites (5’-tagcgcaggtgagatcgatcacctgcgaca-3’) was inserted, inclusive of 30mer linkers enabling assembly. To design the sequences to be inserted, the 32 SHK-derived SDs were reverse translated and sequence optimized using an *E. coli* codon frequency table.^43^ Each sequence was flanked by 30mer linker regions designed for assembly into each of the seven PaqCI-digested target vectors. Genes were synthesized (Twist Bioscience, CA) and full length plasmids were assembled by Gibson assembly (NEBuilder HiFi DNA Assembly, New England Biolabs). Assembled constructs, totaling 224, were PCR screened and sequence verified on the PacBio Sequel IIe platform (Pacific Biosciences, CA), and analyzed using a custom pipeline. Sequence information of 32 SDs and primers used for library creation is available in **Table S3**. And plasmid maps of 7 GFP constructs are available in **Supplementary Data 1**.

### Structural modeling

The predicted structures of SHK SDs and SHK biosensors were generated by ColabFold^15^ with AlphaFold2.^44^ PyMol was used to visualize and edit the models (The PyMOL Molecular Graphics System, Version 3.0 Schrödinger, LLC).

### Screening of the biosensor library

Variants were expressed in *E. coli* strain DH10B (Thermo Fisher Scientific) in LB media supplemented with 100 µg mL^-1^ ampicillin and 0.02% L-arabinose. Proteins were extracted by B-PER bacterial protein extraction reagent (Thermo Fisher Scientific) for the assay of fluorescence brightness and ligand-dependent response at screening. Ligand concentrations are shown in **Table S3**, which were dissolved in 30 mM MOPS and 100 mM NaCl or KCl and pH was adjusted to 7.2. For the silver ion assay, no other salt was included. Technical replicates of *n* = 3 were carried out and average values are shown in **Tables S3**.

### Engineering of biosensors using directed evolution

Further engineering of SHK SD-based biosensors was conducted by directed evolution using previously reported methods.^6,17^ Briefly, for each round, error-prone PCR of the full-length biosensor genes was conducted, and primary screening was done in the context of *E. coli* colonies on agar plates. Bright colonies with the excitation at 470 nm (anywhere from 96 to 384 colonies) were then picked up for protein extraction and fluorescence measurement. For each round, picked up colonies were first expressed in 96 deep-well plates and assayed. Top variants showing the largest Δ*F*/*F* were selected for confirmation assay and one or two top variants were chosen as the template for the next round. After 3 -8 rounds of directed evolution in the whole gene, the final variants of L-serine, succinate, nitrate, boric acid, and Zn^2+^ biosensors were obtained.

### Purification of optimized biosensors

Developed SHK SD-based biosensor variants in pBAD expression vectors containing a N-terminal poly His (6×) tag were expressed in *E. coli* BL21(DE3) or *E. coli* Rosetta 2 (DE3). A single colony was used to inoculate a 5 -10 mL culture of 100 µg mL^-1^ ampicillin LB and grown overnight at 37 °C by shaking at 250 rpm. Saturated culture was then used to inoculate 0.1 -1.0 L of LB or TB supplemented with 100 µg mL^-1^ ampicillin and grown at 37 °C until OD_600_ value of 0.6 was reached. The cell culture was then induced by adding 0.1% [w/v] L-arabinose and grown overnight at room temperature. The next day, cells were harvested by centrifugation at 4 °C and 4,000 rpm for 10 mins. Each cell pellet was resuspended in 5 -25 mL of binding buffer (50 mM Na_2_HPO_4_, 300 mM NaCl, 10 mM imidazole, pH 8.0) and 10 % volume of B-PER. Cells were placed on ice and lysed by sonication and then centrifuged at 12,000 rpm and 4 °C for 30 -45 mins. Lysates were loaded onto a lysis buffer pre-equilibrated Ni-NTA column (Wako). The column was then washed with 5 column volume (CV) of washing buffer (50 mM Na_2_HPO_4_, 300 mM NaCl, 20 mM imidazole, pH = 8.0) and 1 CV of elution buffer (50 mM Na_2_HPO_4_, 300 mM NaCl, 250 mM imidazole, pH 7.2). Protein was eluted with 2 CV of elution buffer and buffer exchanged into ligand minus buffer (100 mM NaCl, 30 mM MOPS, pH = 7.2) using centrifugal spin column (10K MWCO, Thermo Fisher Scientific).

### *In vitro* characterization of optimized biosensors

Fluorescence spectra and intensity for excitation and emission spectra, ligand titration, ligand specificity, and pH titration were measured by Spark plate reader (Tecan). Specific buffer conditions for *in vitro* characterization are provided in **Table S4**. Absorbance spectra were measured using the Shimadzu UV1800 spectrometer and molar extinction coefficients were determined as previously reported.^45^ Fluorescence quantum yields were measured using a Hamamatsu Photonics absolute quantum yield spectrometer (C9920-02G) using an excitation wavelength of 490 nm. Nonlinear curve fitting for the determination of apparent *K*_d_ and p*K*_a_ were conducted using GraphPad Prism version 5.04 or version 10.0.0 for Windows, GraphPad Software, Boston, Massachusetts USA, www.graphpad.com.

### Construction of mammalian expression vectors

The genes encoding biosensors in pBAD vectors were cut with XhoI and HindIIl, and ligated into the same sites of a similarly digested pcDNA3 vector (Thermo Fisher Scientific) using T4 ligase (Thermo Fisher Scientific).

### Imaging of biosensors in HeLa cells

HeLa (American Type Culture Collection; ATCC) cells were maintained in Dulbecco’s modified Eagle medium (DMEM high glucose; Nacalai Tesque) supplemented with 10% fetal bovine serum (FBS; Sigma-Aldrich), and 100 μg mL^-1^ penicillin and streptomycin (Nacalai Tesque). Cells were seeded on 35 mm/glass base dishes (Glass 27 Φ, IWAKI, 3910-035). transiently transfected with the plasmids with lipofectamine (Thermo Fisher Science) in Opti-MEM (Gibco) and imaged within 24 – 72 hours after transfection. IX83 wide-field fluorescence microscopy (Olympus) equipped with a pE-300 LED light source (CoolLED), and a 40× objective lens (numerical aperture (NA) = 1.3; oil), an ImagEM X2 EMCCD camera (Hamamatsu), and Cellsens software (Olympus) were used for the imaging. The filter sets in the imaging were the following specification. Excitation 470/20 nm, dichroic mirror 490 nm dclp, and emission 518/45 nm. Fluorescence images were analyzed with ImageJ software (https://imagej.net/software/fiji/, National Institutes of Health).

For imaging of biosensors in treatment with each target ligand, Hank’s balanced salt solution (HBSS; Nacalai Tesque) supplemented with 10 mM HEPES (Nacalai Tesque) was used as an imaging buffer. Cells were incubated with 4 μM of digitonin for 10 minutes before the imaging. For the L-serine, succinate, nitrate, and boric acid biosensors, HBSS (+) was used and final concentration of 10 mM of ligand was added. For the Zn^2+^ biosensor, HBSS (-), which has no Ca^2+^ or Mg^2+^,was used and a final concentration of 100 μM of ZnCl_2_ was added.

## Acknowledgements

The authors thank Robert Evans for performing DNA assembly and sequence analysis. This research was supported by the Japan Society for the Promotion of Science (JSPS) (24KJ0642 to S.H., 21H00273 and 23H02101 to T.T., and 19H05633, 22H04743, 24H00489, and 24H02267 to R.E.C.). S.H. was supported by a JSPS DC2 fellowship. The work (Award No. 508904, doi.org/10.46936/10.25585/60008749) conducted by the U.S. Department of Energy Joint Genome Institute (https://ror.org/04xm1d337), a DOE Office of Science User Facility, is supported by the Office of Science of the U.S. Department of Energy operated under Contract No. DE-AC02-05CH11231.

## Data availability

Source data are provided with this paper. Plasmid constructs for expression of Serion1, Dicarboff1, Nitron1, Boricon1, and Zincon1, for expression in both bacterial and mammalian cells, will be made available through Addgene. The full DNA and protein sequences of Serion1, Dicarboff1, Nitron1, Boricon1, and Zincon1, are provided in **Supplementary Data 2**.

## Author Contributions

S.H. designed and performed all experiments unless otherwise noted. R.E.C. conceived the project. I.K.B., T.T., and R.E.C. supervised the research. I.K.B performed DNA sequence design. S.H., T.T., and R.E.C. wrote the paper. All authors read and approved the final manuscript.

## Competing interests

The authors declare that they have no competing interests.

## Notes

### Competing Interest Statement

The authors have declared no competing interest.

