## Supplementary Material for "Parallel development of multiple fluorescent protein-based biosensors using domains derived from sensor histidine kinases"

### Supplementary Materials

#### Supplementary Figures

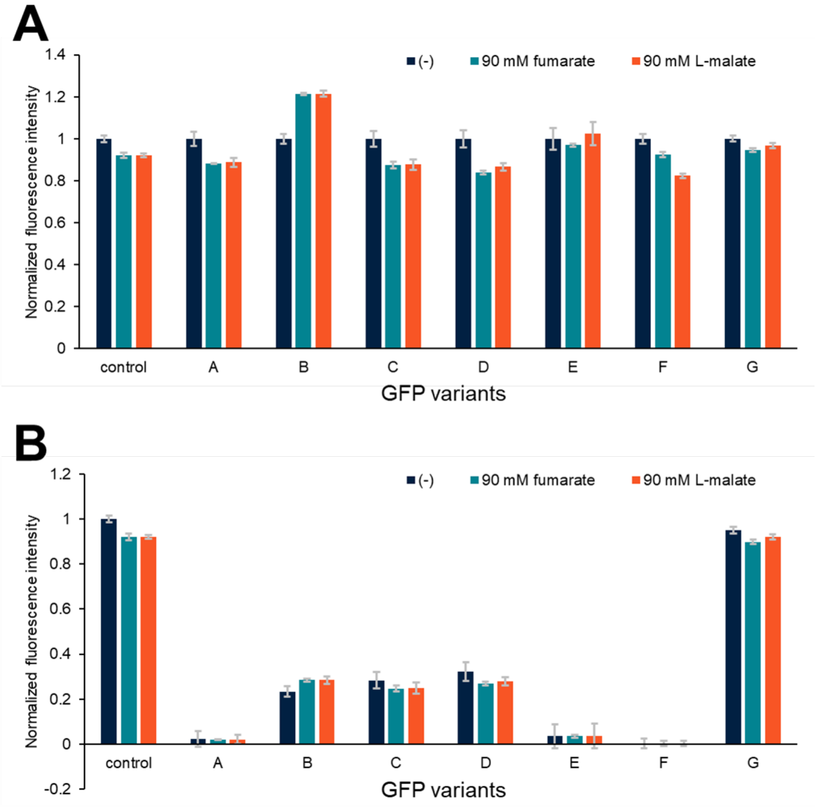



**Figure S1. Fluorescence assay results for testing of initial prototypes incorporating the fumarate- and malate-responsive DcuS SHK SD.**[1] (**A**) Fluorescence assay results of GFP-DcuS variants normalized to the fluorescence intensity of the ligand-unbound state for each construct. (**B**) Fluorescence assay results of GFP-DcuS variants normalized to the fluorescence intensity of a GFP control measured in ligand (-) buffer. From left to right on the X-axis are the various tested constructs including control (GFP alone), followed by GFP and linkers derived from Citron1 (**A**), Citroff1 (**B**), iLACCO1 (longer linker) (**C**), iLACCO1 (no linker) (**D**), eLACCO2 (**E**), ncpGCaMP6 (**F**), and mNG-GECO1 (**G**). $n = 3$ technical replicates, mean ± s.d.

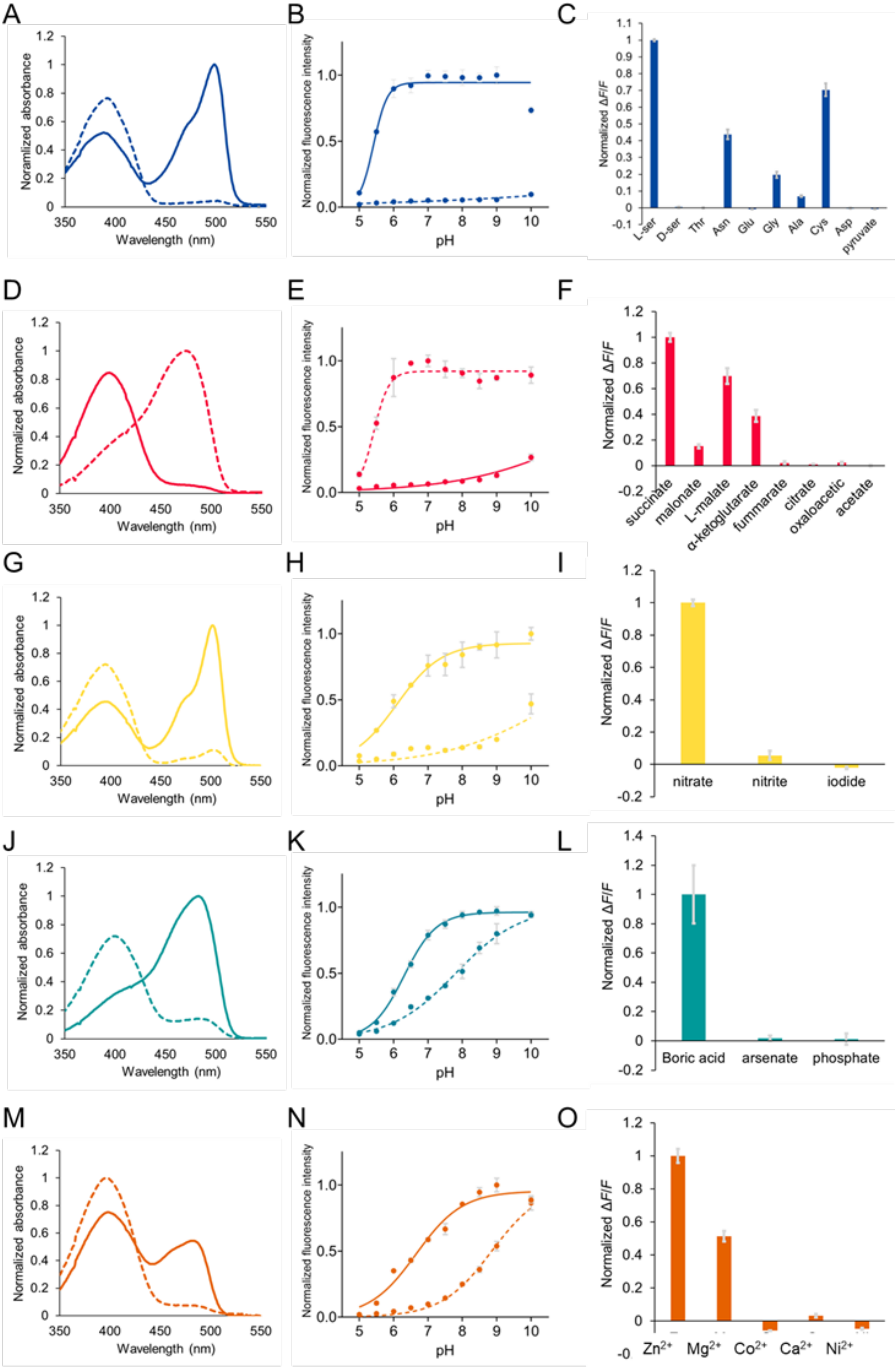

A
Noramlized absorbance
0 0.2 0.4 0.6 0.8 1 1.2
350 400 450 500 550
Wavelength (nm)
B
Normalized fluorescence intensity
0.0 0.5 1.0
5 6 7 8 9 10
pH
C
Normalized Δ*F*/*F*
-0.1 0 0.1 0.2 0.3 0.4 0.5 0.6 0.7 0.8 0.9 1 1.1
L-ser
D-ser
Thr
Asn
Glu
Gly
Ala
Cys
Asp
pyruvate
D
Normalized absorbance
0 0.2 0.4 0.6 0.8 1 1.2
350 400 450 500 550
Wavelength (nm)
E
Normalized fluorescence intensity
0.0 0.5 1.0
5 6 7 8 9 10
pH
F
Normalized Δ*F*/*F*
-0.2 0 0.2 0.4 0.6 0.8 1 1.2
succinate
malonate
L-malate
α-ketoglutarate
fummarate
citrate
oxaloacetic
acetate
G
Normalized absorbance
0 0.2 0.4 0.6 0.8 1 1.2
350 400 450 500 550
Wavelength (nm)
H
Normalized fluorescence intensity
0.0 0.5 1.0
5 6 7 8 9 10
pH
I
Normalized Δ*F*/*F*
-0.2 0 0.2 0.4 0.6 0.8 1 1.2
nitrate
nitrite
iodide
J
Normalized absorbance
0 0.2 0.4 0.6 0.8 1 1.2
350 400 450 500 550
Wavelength (nm)
K
Normalized fluorescence intensity
0.0 0.5 1.0
5 6 7 8 9 10
pH
L
Normalized Δ*F*/*F*
-0.2 0 0.2 0.4 0.6 0.8 1 1.2 1.4
Boric acid
arsenate
phosphate
M
Normalized absorbance
0 0.2 0.4 0.6 0.8 1 1.2
350 400 450 500 550
Wavelength (nm)
N
Normalized fluorescence intensity
0.0 0.5 1.0
5 6 7 8 9 10
pH
O
Normalized Δ*F*/*F*
-0 0 0.2 0.4 0.6 0.8 1 1.2
$Zn^{2+}$
$Mg^{2+}$
$Co^{2+}$
$Ca^{2+}$
$Ni^{2+}$

**Figure S2. Additional characterization of newly developed biosensors.** (**A-C**) Results for Serion1. Absorbance spectra of Serion1 in the presence and absence of 10 mM L-serine (**A**), pH titration of Serion1 in the presence and absence of 10 mM L-serine (**B**), and molecular specificity of Serion1 (**C**). Ligand concentrations of 90 mM were used for the specificity assay. (**D-F**) Results for Dicarboff1 represented as in (**A-C**). (**G-I**) Results for Nitron1 represented as in (**A-C**). (**J-L**) Results for Boricon1 represented as in (**A-C**). Ligand concentrations of 90 mM of boric acid, 9 mM arsenate, 90 mM phosphate was used for the specificity assay in (**L**) (**M-O**) Results for Zincon1 represented as in (**A-C**). Ligand concentrations of 9 mM were used for the specificity assay except for $Zn^{2+}$ (25 μM). $n$ = 3 technical replicates, mean ± s.d. for pH titrations and molecular specificity. Specific buffer conditions are described in **Table S4**.

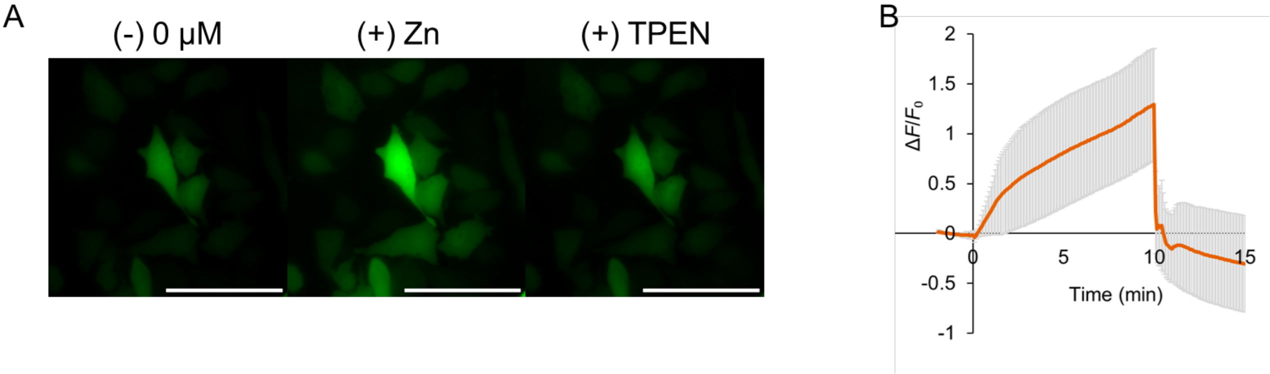



**Figure S3. HeLa cell imaging with Zincon1. A.** Snapshots of digitonin-treated HeLa cells expressing Zincon1 before and after the addition of reagents. Scale bars represent 100 μm. **B.** Time course of $\Delta F/F_0$ of Zincon1 upon the addition of 10 μM $ZnCl_2$ at t = 0 and 200 μM of TPEN was added at t = 10 mins. $n$ = 17 cells, mean ± s.d.

### Supplementary Tables

**Table S1.** Details of linker sequences of the GFP and mNeonGreen (mNG) variants used in this work. The last residue of the FP before the N-terminal linker (residue 145 of GFP and 136 of mNG) has previously been defined as the first gate post residue (purple and bold).[2] The first residue of the FP after the C-terminal linker (residue 148 of GFP and 139 of mNG) has been defined as the second gate post residue (orange and bold). Linker sequences are underlined and “sd” indicates the SHK-derived SD. Under this convention, the SD replaces the ‘bulge’ residues 146 and 147 of GFP (137 and 138 of mNG).[2]

| Label | Original biosensor (citation) | Overall structure of GFP or mNG domain |
| --- | --- | --- |
| A | Citron1 [3] | N-GFP[1-144]-**M**V---sd---S**N**-GFP[149-238]-C |
| B | Citroff1 [3] | N-GFP[1-144]-**W**Q---sd---P**N**-GFP[149-238]-C |
| C | iLACCO1 [4] | N-GFP[1-144]-**L**EE--sd---R**K**-GFP[149-238]-C |
| D | iLACCO1 [4] | N-GFP[1-144]-**L**EE--sd----**K**-GFP[149-238]-C |
| E | eLACCO2 [5] | N-GFP[1-144]-**F**NDG-sd-DWS**H**-GFP[149-238]-C |
| F | ncpGaMP6 [6] | N-GFP[1-144]-**L**P---sd---L**E**-GFP[149-238]-C |
| G | mNG-GECO1 [7] | N-mNG[1-135]-**T**R---sd--DW**N**-mNG[140-236]-C |

**Table S2.** Details of the 32 SHK-derived SDs used in this work. Table adapted from Matilla *et al*. [8].

| Label | Protein name (given name) | Ref. Seq/ UniProt | Strain | LBD family | Tested ligands | PDB | Ref. |
|---|---|---|---|---|---|---|---|
| 1 | MaeK | CAQ68121.1 | *Lactobacillus case*i BL23 | sCache_3_2 | $Mg^{2+}$ | N/A | 9 |
| 2 | CusS | WP_000253839.1 | *E. coli* K12 | sCache_3_2 | $Ag^{2+}$ | 5KU5 | 10,11 |
| 3 | CtpM | WP_010895628.1 | *P. aeruginosa* PAO1 | sCACHE_2 | L-malate | N/A | 12,13 |
| 4 | PscD | POF36791.1 | *P. syringae pv. actinidiae* NZ-V13 | sCACHE_2 | Glycolate<br>Acetate | 5G4Y<br>5G4Z | 14 |
| 5 | Adeh_3718 | WP_011422766.1 | *Anaeromyxobacter dehalogenans* 2CP-C | sCACHE_2 | Acetate | 4K08 | 15 |
| 6 | RIMD 2210633 | WP_005489697.1 | *Vibrio parahaemolyticus* O3 :K6 | sCACHE_2 | Pyruvate | 4EXO | 16 |
| 7 | Htc2 | WP_022519604.1 | *Halomonas titanicae* KHS3 | sCACHE_2 | L-malate | N/A | 17 |
| 8 | PhoQ (PhoQ_A) | WP_001031687.1 | *Salmonella enterica sv. Typhimurium* LT2 | PhoQ_Sensor | $Mg^{2+}$ | 1YAX | 18 |
| 9 | PhoQ (PhoQ_B) | WP_003082438.1 | *P. aeruginosa* PAO1 | PhoQ_Sensor | $Ca^{2+}$ | N/A | 19,20 |
| 10 | PhoQ (PhoQ_C) | WP_000735412.1 | *E. coli* K12 | PhoQ_Sensor | $Mg^{2+}$ | N/A | 21 |
| 11 | BT1754 | WP_011107962.1 | *Bacteroides thetaiotaomicron* ATCC 29148 | Peripla_BP_4 | Fructose | 2X7X | 22 |
| 12 | KinB | WP_003114120.1 | *P. aeruginosa* PAO1 | KinB_sensor | Inorganic phosphate | 3KKB | 23 |
| 13 | MCP18870 | WP_007014123 | *Novosphingobium pentaromativorans* US6-1 | CHASE3 | Pyrene | N/A | 24 |

| | | | | | | | |
|---|---|---|---|---|---|---|---|
| 14 | Tar | WP_001297437.1 | *E. coli* K12 | TarH | L-Asp | 4Z9H | 25,26 |
| 15 | Tsr | WP_000919536.1 | *E. coli* K12 | TarH | L-Ser | 3ATP | 26 |
| 16 | NarQ | WP_001300881.1 | *E. coli* K12 | PilJ | Nitrate | 6XYN | 27 |
| 17 | NarX | WP_000918073.1 | *E. coli* K12 | PilJ | Nitrate | 3EZH | 28 |
| 18 | McpN | WP_003114783.1 | *P. aeruginosa* PAO1 | PilJ | Nitrate | 6GCV | 29 |
| 19 | McpB | WP_011003292.1 | *Ralstonia pseudosolanacearum* Ps29 | 4HB_MCP_1 | Boric acid | N/A | 30 |
| 20 | MCP2201 | ACY32947.1 | *Comamonas testosteroni* CNB-2 | 4HB_MCP_1 | Citrate | 6ITS | 31 |
| 21 | DctB (DctB_A) | WP_010895452.1 | *Vibrio cholerae* MO45 | dCache_1 | Succinate | 3BY9 | 1 |
| 22 | DctB (DctB_B) | WP_010976309.1 | *Sinorhizobium meliloti* 1021 | dCache_1 | Succinate | 3E4O | 32 |
| 23 | KinD | WP_010886497.1 | *Bacillus subtilis* 168 | dCache_1 | Pyruvate | 4JGP | 33 |
| 24 | Tlp10 | WP_002865311.1 | *Campylobacter jejuni* NCTC 11168 | DAHL | Arg<br>Asp<br>Ile | N/A | 34 |
| 25 | AbfS | WP_012487420.1 | *Cellvibrio japonicus* Ueda107 | AbfS_sensor | Xylotriose | 2VA0 | 35 |
| 26 | RssA | Q8GP19 | *Serratia marcescens* CH-1 | 2CSK_N | $Fe^{3+}$ | N/A | 36 |
| 27 | McpA | WP_010953225.1 | *P. putida* KT2440 | dCACHE_1 | Mixture of A.A. | N/A | 37 |
| 28 | McpU | WP_010952371.1 | *P. putida* KT2440 | dCACHE_1 | Putrescine<br>Spermidine | 6F9G | 38 |

| | | | | | | | |
|---|---|---|---|---|---|---|---|
| 29 | PctA | WP_003148125.1 | *P. aeruginosa* PAO1 | dCACHE_1 | Mixture of A.A. | 5T7M<br>5T65<br>5LTX | 39 |
| 30 | PctB | WP_003148126.1 | *P. aeruginosa* PAO1 | dCACHE_1 | Mixture of A.A. | 5LT9<br>5LTO | 39 |
| 31 | PctC | WP_003148124.1 | *P. aeruginosa* PAO1 | dCACHE_1 | Mixture of A.A. | 5LTV | 39 |
| 32 | CzcS | WP_003113318.1 | *P. aeruginosa* PAO1 | LBD not annotated, sCache_3_2 | $Zn^{2+}$ | 5GPO | 40 |

**Table S3.** Tabulated results for the fluorescent responses obtained from screening a library of 224 biosensor prototypes. The variants that exhibited negligible fluorescence are described as NF.

| Numbering | | 1 | 2 | 3 | 4a | 4b | 5 | 6 | 7 | 8 | 9 | 10 | 11 |
|---|---|---|---|---|---|---|---|---|---|---|---|---|---|
| Protein name (Labeled) | | MaeK | CusS | CtpM | PscD | PscD | Adeh | RMID | Htc2 | PhoQ_A | PhoQ_B | PhoQ_C | BT1754 |
| HK category | | sCache_3_2 | sCache_3_2 | sCache_2 | sCache_2 | sCache_2 | sCache_2 | sCache_2 | sCache_2 | PhoQ | PhoQ | PhoQ | Peripla_BP_4 |
| Ligand | | $MgCl_2$ 9 mM | AgCl 90 μM | malate 9 mM | acetate 9 mM | glycolate 9 mM | acetate 9 mM | pyruvate 9 mM | malate 9 mM | $MgCl_2$ 9mM | $CaCl_2$ 9mM | $MgCl_2$ 9mM | fructose 9 mM |
| GFP | control | -0.038 | -0.075 | -0.072 | -0.055 | -0.085 | -0.069 | -0.041 | 0.016 | -0.028 | -0.006 | 0.001 | -0.043 |
| GFP and linker | A | -0.077 | 0.116 | -0.017 | -0.061 | -0.065 | -0.008 | -0.016 | -0.06 | 0.031 | 0.006 | 0.101 | -0.031 |
| | B | -0.045 | -0.38 | -0.043 | -0.039 | -0.078 | -0.023 | 0.006 | 0.055 | -0.1 | -0.176 | 0.024 | -0.015 |
| | C | -0.058 | 0.097 | -0.065 | -0.015 | -0.044 | -0.008 | -0.033 | -0.14 | 0.014 | 0.011 | 0.049 | NF |
| | D | -0.087 | -0.099 | -0.098 | -0.039 | -0.06 | -0.099 | -0.022 | -0.135 | 0.055 | 0.057 | 0.016 | NF |
| | E | -0.015 | -0.114 | -0.106 | -0.047 | -0.086 | 0.011 | -0.032 | -0.011 | 0.006 | -0.36 | 0.069 | 0.003 |
| | F | 0.056 | -0.415 | -0.072 | -0.019 | 0 | 0.013 | 0.066 | -0.07 | 0.026 | 0.333 | 0.139 | NF |
| | G | -0.01 | 0.018 | 0.019 | -0.06 | -0.095 | -0.061 | -0.029 | 0.009 | -0.037 | 0.046 | 0.017 | -0.07 |

| Numbering | | 12 | 13 | 14 | 15 | 16 | 17 | 18 | 19 | 20 | 21 | 22 | 23 |
|---|---|---|---|---|---|---|---|---|---|---|---|---|---|
| Protein name (Labeled) | | KinB | MCP18870 | Tar | Tsr | NarQ | NarX | McpN | McpB | MCP2201 | DctB_A | DctB_B | KinD |

| | | | | | | | | | | | | | |
|---|---|---|---|---|---|---|---|---|---|---|---|---|---|
| HK category | | KinB_sensor | CHASE3 | TarH | TarH | PilJ | PilJ | PilJ | 4HB_MCP_1 | 4HB_MCP_1 | dCache_1 | dCache_1 | dCache_1 |
| Ligand | | Sodium phosphate 9 mM | Saturated pyrene | 9 mM Asp | 9 mM Ser | 9 mM sodium nitrate | 9 mM sodium nitrate | 9 mM sodium nitrate | 9 mM boric acid | 9 mM citrate | 9 mM succinate | 9 mM succinate | 9 mM pyruvate |
| GFP | control | -0.053 | -0.017 | -0.06 | -0.036 | -0.024 | -0.023 | -0.033 | -0.04 | 0.015 | -0.05 | -0.055 | -0.031 |
| GFP and linker | A | -0.037 | -0.006 | -0.022 | 0.111 | 0.036 | -0.059 | -0.564 | -0.136 | 0.023 | NF | 0.076 | NF |
| | B | -0.001 | 0.016 | 0.012 | -0.012 | -0.093 | -0.015 | -0.21 | -0.014 | -0.047 | 0 | 0.114 | 0.024 |
| | C | NF | NF | NF | NF | NF | NF | NF | -0.046 | 0.072 | NF | NF | -0.038 |
| | D | NF | NF | NF | NF | NF | NF | NF | -0.044 | 0.045 | NF | NF | NF |
| | E | -0.015 | -0.025 | -0.068 | -0.06 | 0.037 | -0.042 | 0.134 | -0.072 | 0.012 | -0.071 | -0.153 | -0.058 |
| | F | NF | NF | NF | NF | NF | -0.049 | -0.011 | 0.028 | -0.025 | NF | NF | NF |
| | G | -0.035 | -0.012 | -0.037 | -0.082 | 0 | -0.029 | -0.087 | -0.065 | -0.034 | -0.042 | -0.068 | -0.023 |

| Numbering | 24a | 24b | 24c | 25 | 26 | 27 | 28a | 28b | 29 | 30 | 31 | 32 |
|---|---|---|---|---|---|---|---|---|---|---|---|---|
| Protein name (Labeled) | Tlp10 | Tlp10 | Tlp10 | AbfS | RssA | McpA | McpU | McpU | PctA | PctB | PctC | CzcS |
| HK category | DAHL | DAHL | DAHL | AbfS_sensor | dCache_1 | dCache_1 | dCache_1 | dCache_1 | dCache_1 | dCache_1 | dCache_1 | sCache_3_2 |

| Ligand | | 9 mM Asp | 9 mM Arg | 9 mM Ile | 900 μM xylotriose | 90 μM Fe3+ | 900 μM A.A* | 9 mM putrescine | 9 mM spermidine | 900 μM A.A* | 900 μM A.A* | 900 μM A.A* | 900 μM $ZnCl_2$ |
|---|---|---|---|---|---|---|---|---|---|---|---|---|---|
| GFP | control | -0.059 | -0.021 | -0.058 | -0.056 | -0.062 | -0.002 | -0.033 | -0.032 | -0.034 | -0.029 | -0.044 | -0.113 |
| GFP and linker | A | -0.018 | 0.082 | -0.047 | 0.004 | -0.123 | -0.085 | NF | NF | 0.008 | -0.128 | NF | -0.387 |
| | B | -0.023 | 0.088 | -0.084 | 0.004 | -0.154 | -0.069 | NF | NF | 0.05 | NF | NF | 0.208 |
| | C | -0.08 | 0.055 | -0.015 | NF | NF | NF | NF | NF | -0.038 | NF | NF | NF |
| | D | 0.005 | 0.095 | 0.043 | NF | NF | NF | NF | NF | NF | NF | NF | NF |
| | E | -0.088 | 0.037 | -0.068 | -0.025 | -0.104 | 0.01 | 0.017 | 0.034 | 0.044 | -0.059 | -0.025 | 0.498 |
| | F | -0.024 | 0.077 | -0.026 | -0.017 | NF | NF | NF | NF | NF | NF | NF | NF |
| | G | -0.03 | 0.056 | -0.011 | -0.04 | -0.197 | -0.02 | NF | NF | -0.003 | NF | -0.027 | -0.039 |

*For the assays using A.A mixture, the solution contained 1 mM each of Leu, Tyr, Asp, Trp, Ala, Ile, Asn, Val, Gln, Pro, Thr, Arg, Met, His, Phe, Cys, and Ser in 100 mM NaCl and 30 mM MOPS at pH 7.2 was used.

**Table S4**. Buffer conditions used for in vitro characterization of each biosensor.

| Biosensor (target) | Excitation and emission spectra | Ligand titration (mixing (-) and (+) buffers for each concentration) | pH titration | Absorbance spectra and QY |
|---|---|---|---|---|
| Serion1 (L-serine) | (-) 100 mM NaCl, 30 mM MOPS | (-) 100 mM NaCl, 30 mM MOPS | (-) 100 mM NaCl, 30 mM sodium acetate, 30 mM Tris, 30 mM dicarbonate, 30 mM MOPS | (-) 100 mM NaCl, 30 mM MOPS |
| | (+) 100 mM NaCl, 30 mM MOPS, 90 mM L-serine | (+) 100 mM NaCl, 30 mM MOPS, 100 mM L-serine | (+) 100 mM NaCl, 30 mM sodium acetate, 30 mM Tris, 30 mM dicarbonate, 30 mM MOPS, 10 mM L-serine | (+) 100 mM NaCl, 30 mM MOPS, 10 mM L-serine |
| Dicarboff1 (succinate) | (-) 100 mM NaCl, 30 mM MOPS | (-) 100 mM NaCl, 30 mM MOPS | (-) 100 mM NaCl, 30 mM sodium acetate, 30 mM Tris, 30 mM dicarbonate, 30 mM MOPS | (-) 100 mM NaCl, 30 mM MOPS |
| | (+) 100 mM NaCl, 30 mM MOPS, 90 mM disodium succinate hexahydrate | (+) 100 mM NaCl, 30 mM MOPS, 100 mM disodium succinate hexahydrate | (+) 100 mM NaCl, 30 mM sodium acetate, 30 mM Tris, 30 mM dicarbonate, 30 mM MOPS, 10 mM disodium succinate hexahydrate | (+) 100 mM NaCl, 30 mM MOPS, 10 mM disodium succinate hexahydrate |
| Nitron1 (nitrate) | (-) 100 mM NaCl, 30 mM MOPS | (-) 100 mM NaCl, 30 mM MOPS | (-) 100 mM NaCl, 30 mM sodium acetate, 30 mM Tris, 30 mM dicarbonate, 30 mM MOPS | (-) 100 mM NaCl, 30 mM MOPS |
| | (+) 100 mM NaCl, 30 mM MOPS, 90 mM sodium nitrate | (+) 100 mM NaCl, 30 mM MOPS, 90 mM sodium nitrate | (+) 100 mM NaCl, 30 mM sodium acetate, 30 mM Tris, 30 mM dicarbonate, 30 mM MOPS, 100 mM sodium nitrate | (+) 100 mM NaCl, 30 mM MOPS, 10 mM sodium nitrate |
| Boricon1 (boric acid) | (-) 100 mM NaCl, 30 mM MOPS | (-) 100 mM NaCl, 30 mM MOPS | (-) 100 mM NaCl, 30 mM sodium acetate, 30 mM Tris, 30 mM dicarbonate, 30 mM MOPS | (-) 100 mM NaCl, 30 mM MOPS |
| | (+) 100 mM NaCl, 30 mM MOPS, 90 mM boric acid | (+) 100 mM NaCl, 30 mM MOPS, 90 mM boric acid | (+) 100 mM NaCl, 30 mM sodium acetate, 30 mM Tris, 30 mM dicarbonate, 30 mM MOPS, 100 | (+) 100 mM NaCl, 30 mM MOPS, 10 mM boric acid |

| | | | | |
|---|---|---|---|---|
| | | | mM boric acid | |
| Zincon1 ($Zn^{2+}$) | (-) 100 mM KCl, 30 mM MOPS | (-) 100 mM KCl, 30 mM MOPS | (-) 100 mM NaCl, 30 mM sodium acetate, 30 mM Tris, 30 mM dicarbonate, 30 mM MOPS | (-) 100 mM KCl, 30 mM MOPS |
| | (+) 100 mM KCl, 30 mM MOPS, 18 μM $ZnCl_2$ | (+) 100 mM KCl, 30 mM MOPS, 100 μM $ZnCl_2$ | (+) 100 mM NaCl, 30 mM sodium acetate, 30 mM Tris, 30 mM dicarbonate, 30 mM MOPS, 10 μM $ZnCl_2$ | (+) 100 mM KCl, 30 mM MOPS, 25 μM $ZnCl_2$ |
